# CeLLaTe: an expert-annotated corpus of cell types, cell lines, and tissues in biomedical literature

**DOI:** 10.64898/2026.12.01.769695

**Authors:** Christine A. Withers, Ray Stefancsik, Amina M. Rufai, Aravind Venkatesan, Santosh Tirunagari, Matt Jeffryes, Noel O’Boyle, Melissa Harrison, Barbara Zdrazil

## Abstract

Contextualising target-disease associations with cellular and tissue information is increasingly important for prioritising drug discovery hypotheses, yet extracting this information from the biomedical literature at scale remains a bottleneck. We present a dataset for Cell Type, Cell Line, and Tissue entities, named CeLLaTe (**C**e**L**l type, Cell **L**ine **a**nd **T**issue **e**ntities). The resulting dataset comprises 34 full-text articles, 7,800 sentences, and 8,113 annotated entity spans, with 40% of sentences containing at least one annotation. Annotation guidelines were developed to ensure consistency, producing data with an inter-annotator agreement score (Cohen’s Kappa coefficient) of 0.925. Annotation styles were amended when downstream NER model performance indicated alterations necessary to improve the model. The resulting dataset is publicly available on Hugging Face in the industry-standard inside–outside–beginning (IOB) format, readable directly into users’ Python workflows using the Hugging Face ‘datasets’ library.

## 1 Background & Summary

### 1.1 Background

The exponential growth of biomedical literature presents both an unprecedented opportunity and a practical challenge: while publications encode a vast amount of knowledge about biological entities such as cell types, cell lines, and tissues, manually extracting and synthesising this information at scale is beyond the reach of individual research groups and most organisations. The pre-existing named-entity recognition (NER) pipeline, created and hosted by Europe PMC [1], extracts data from the scientific literature by capturing mentions of drugs, genes/proteins, and diseases through the use of an NER model. Increasing the types of entities covered in this pipeline will allow for more nuanced findings relating to target-disease associations. The entity types covered by CeLLaTe make it possible to situate these findings in biological context – for example: *‘In which cell type or tissue is a given gene expressed?’*, *‘Where does a particular biological process take place?’*, *‘In which model cell line was an observed change reported?’*. Open Targets [2] is a public–private partnership that integrates evidence from genetics, genomics, transcriptomics, drugs, animal models, and the scientific literature to aid the systematic identification and prioritisation of drug targets. The project ‘Automating Knowledge Management’ (OTAR3088), funded by Open Targets, was established to extend current knowledge extraction pipelines, broadening the coverage of data entities extracted from scientific literature.

CeLLaTe was created to provide a high-quality, gold-standard resource for downstream NER model production. It combines 24 manually-curated articles with an existing open-access dataset (CC-BY-SA) sourced from the ‘CellFinder’ project [3], comprising 10 full-text articles from the stem cell research domain. CellFinder is a data repository and portal that provides a unified source of stem-cell-related data from curated databases and the scientific literature. Its text corpus [4] amounts to around 2,100 sentences and 5,200 annotated entity spans. These texts were originally annotated for six entity types (‘*anatomical parts*’, ‘*cell components*’, ‘*cell lines*’, ‘*cell types*’, ‘*gene/protein*’ and ‘*species*’) by two expert curators, with an overall Inter-annotator agreement (IAA) of around 80%. Given the aims of our work, a subset of these entity types (‘*anatomical parts*’, ‘*cell lines*’ and ‘*cell types*’) was carried forward into the CeLLaTe dataset. This subset contains 3418 entity spans.

Extending the CeLLaTe dataset through manual curation provided the opportunity to shape the data more precisely for its intended purpose. Thus, open-access publications from the scientific domains of medicinal chemistry/pharmacology (a rich source of cell line terminology)/pharmacology (a rich source of cell line terminology) and single-cell transcriptomics biology (a rich source of newer cell types and tissues) (a rich source of newer cell types and tissues) were added. These publicationThese publication were also also chosen to cover more recent research trends, in contrast to the older CellFinder data.

In the course of annotating these papers, it became clear that this strategy helped both balance the distribution of annotation spans across entity types and broaden the diversity of entity spans within each type. The additional 24 manually-curated articles which complete CeLLaTe were also annotated by two domain-expert curators. Articles were annotated for mentions of ‘*cell type*’, ‘*cell line*’, and ‘*tissue*’ terms, defined by the annotation guidelines provided as part of this manuscript. To ensure quality, an IAA score was calculated – this *κ* score of 0.925 showed high agreement between the two curators and ensured their work was in accordance with one another and with the annotation guidelines. The resulting dataset is provided in the HuggingFace IOB (inside–outside–beginning) format in its entirety and separated into train, test and validation splits (for use in NER model training).

CeLLaTe is well-suited for reuse in NER model development. In fact, we have used the gold-standard dataset to build a transformer-based pipeline for automated extraction of cellular context from scientific papers; the specifics of this machine learning pipeline will be published elsewhere. Other downstream applications may also include the creation of relationship extraction models. As NER pipelines increasingly annotate multiple co-occurring entity types, e.g., cell types, tissues, diseases, and genes/proteins across the scientific literature, CeLLaTe provides a foundation for training models that identify semantic relationships between these entities. For example, a relationship extraction model could learn to link cell types to gene/proteins. An example sentence here would be ‘*CD8+ T cells expressed high levels of PD-1* ‘. There is a relationship here between a cell type (‘*CD8+ T cell* ‘) and a gene/protein (‘*PD-1* ‘). Extraction of such relationships could support the construction of knowledge graphs connecting cell types, genes, and tissue contexts.

Further applications include the fine-tuning of annotation guidelines and the instruction of large language models (LLMs). LLMs are capable of following structured annotation guidelines provided as in-context instructions; this capability can be used to assess how descriptive and well-formed a set of defined annotation guidelines are. Annotation errors produced by the agent can be reviewed, enabling iterative refinement of the guidelines [5].

The CeLLaTe dataset could therefore serve as a benchmark against which an agentic model can be assessed. It has been shown that annotating texts without clear guidelines, using an LLM, is unreliable, but providing annotation guidelines substantially improves performance [6]. It is feasible to carry out annotation of a large volume of articles for CeLLaTe entity types, though reaching a gold-standard dataset would still require review and curation by subject matter experts.

Vollmar et al. (2024) [7] present a similar effort in NER data production, through their creation of a dataset of ‘protein structure feature’ annotations in the scientific literature. Their work involved multiple expert curators manually annotating articles using formal annotation guidelines. Similarly to CeLLaTe, this dataset was used to train an NER model. The group carried out iterative refinement of the data through a human–in–the–loop cycle of improvements, wherein curators corrected the NER model’s predictions, and corrections were passed back to the model for training. This highlights that the training data set of a new NER model must be of the highest quality to ensure model performance is at its best – a major driving force in the annotation methods of the CeLLaTe work.

Similar to our work, the CellLink corpus [8] annotates over 22,000 ‘cell population’ mentions in recent articles (2019-2024) sourced from the biomedical literature. The authors describe the rapid expansion in cell type terminology in recent years, driven by the uptake of single-cell transcriptomics technologies being the main motivation behind these works. CellLink was created by expert curators, with the same downstream use case as CeLLaTe of NER model training. The differences between these data lie in the coverage and style of annotations carried out. CellLink strategically sampled sections of text rather than annotating full text articles – increasing sampling of infrequent characteristics and prioritising those related to their focus – identifying newly reported cell types and mapping them back to the Cell Ontology [9]. Sampling of text containing terms outside of their focus, such as cell lines, was decreased. In contrast, CeLLaTe was produced through the annotation of full text articles. This was driven by the end use case of our data corpus - the output NER model trained on CeLLaTe will be used to annotate the literature *en masse*, via the Europe PMC literature pipeline.

Furthermore, annotations of cell types were more granular in the CellLink project – with labels defined as ‘*cell phenotype*’, ‘*heterogeneous cell population*’ or ‘*vague cell population*’. This was in part motivated by the aim to capture a high coverage of the Cell Ontology [9], alongside allowing the identification of motifs or styles in cell type naming. These complications in naming standards were also encountered during the annotation of the CeLLaTe dataset. In particular, for ‘*cell type*’ and ‘*tissue*’ entity types. Considerable effort went into the formal definition of ‘vague or ambiguous’ terms in the annotation guidelines, as described in the *Methods* section.

### 1.2 Summary

CeLLaTe comprises 7,800 sentences, and 8,113 annotated entity spans, with 40% of sentences containing at least one annotation. Figures 1-3 provide a visual overview of the dataset’s entity composition, source structure, and vocabulary range.

**Figure 1.**
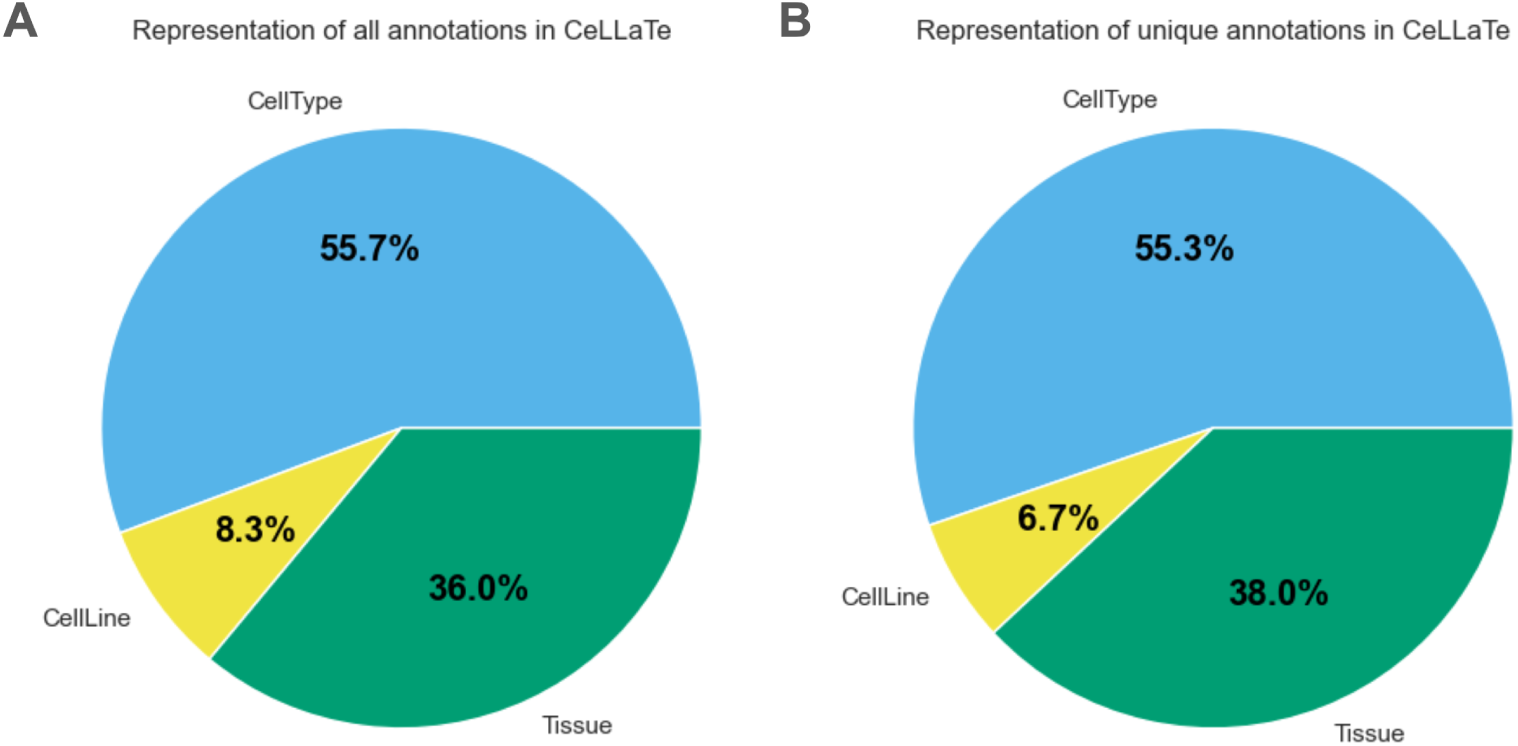
Entity type distribution across the CeLLaTe corpus. Proportions of annotated spans attributed to each of the three entity types – ‘Cell Type’, ‘Cell Line’, and ‘Tissue’ – across all 34 full-text articles in the CeLLaTe dataset. **1A** shows proportions of all annotations counted in the CeLLaTe corpus (8113 annotation spans in total, per entity type this is Cell Type: 4518, Cell Line: 672, and Tissue: 2923 respectively). **1B** details proportions of all unique annotations (2347 unique annotations, per entity type this is Cell Type: 1297, Cell Line: 157, and Tissue: 893 respectively).

**Figure 1** shows the overall distribution of the three entity types across the full corpus. ‘*Cell type*’ annotations are the most prevalent, accounting for 55.7% of all spans, followed by ‘*Tissue*’ with 36.0 % and ‘*Cell line*’ with 8.3% (**Figure 1A**). **Figure 1B** shows the distribution of unique annotations in CeLLaTe, with ‘unique’ being defined as a distinct annotation span and entity type pair (e.g. [‘*macrophage*’, ‘*CellType*’]). Achieving sufficient representation across all three classes, in particular the less frequent ‘*Cell Line*’ spans, was a deliberate design consideration: the downstream NER model trained on CeLLaTe will be deployed for large-scale annotation of the scientific literature via the Europe PMC pipeline, and must reliably distinguish between all three entity types in naturally occurring text.

**Figure 2** breaks down the raw annotation counts for each entity type by source group, revealing distinct biological signatures across the three components of CeLLaTe. Pharmacological articles are dominated by cell line mentions (207 of 408 spans, 51% of total annotations), consistent with their origin in ChEMBL bioactivity assays, which routinely report the specific cultured cell line (e.g., HeLa, A549) used to generate pharmacological data. CellFinder articles show a profile where cell type annotations dominate mentions (2,054 of 3,418 spans, 60%) alongside substantial tissue (27%) and cell line (13%) representation, reflecting the stem cell and developmental biology focus of the original corpus. Single-cell transcriptomics articles are the most tissue- and cell type-rich source, together accounting for over 99% of their annotations (2,318 cell type and 1,942 tissue spans), while cell line mentions are almost entirely absent (27 spans, under 1%) — an expected pattern, since studies in the domain of single-cell transcriptomics typically profile primary tissue samples and native cell populations rather than immortalised cell lines. Together, these complementary distributions illustrate why combining all three source groups was necessary to achieve adequate coverage of all three CeLLaTe entity types: no single source alone provides balanced representation, but their combination compensates for each other’s gaps — most notably for cell line, which relies almost entirely on the Pharmacological and CellFinder sources given its near-absence from single-cell transcriptomics literature.

**Figure 2.**
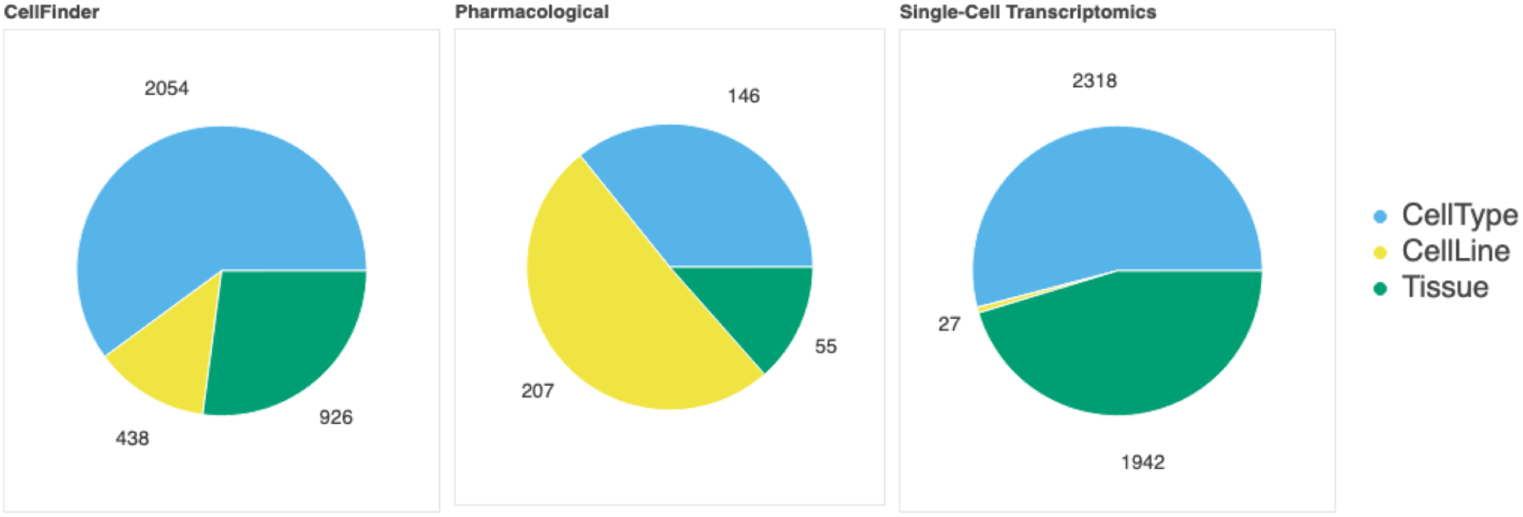
Counts of all annotations (including duplicate terms) per entity type in ‘Tissue’, ‘Cell Type’ and ‘Cell Line’, across each source group of the CeLLaTe corpus. The CellFinder source is composed of 10 articles, Pharmacological sources of 12 and Single-cell transcriptomics of 12.

**Figure 3.**
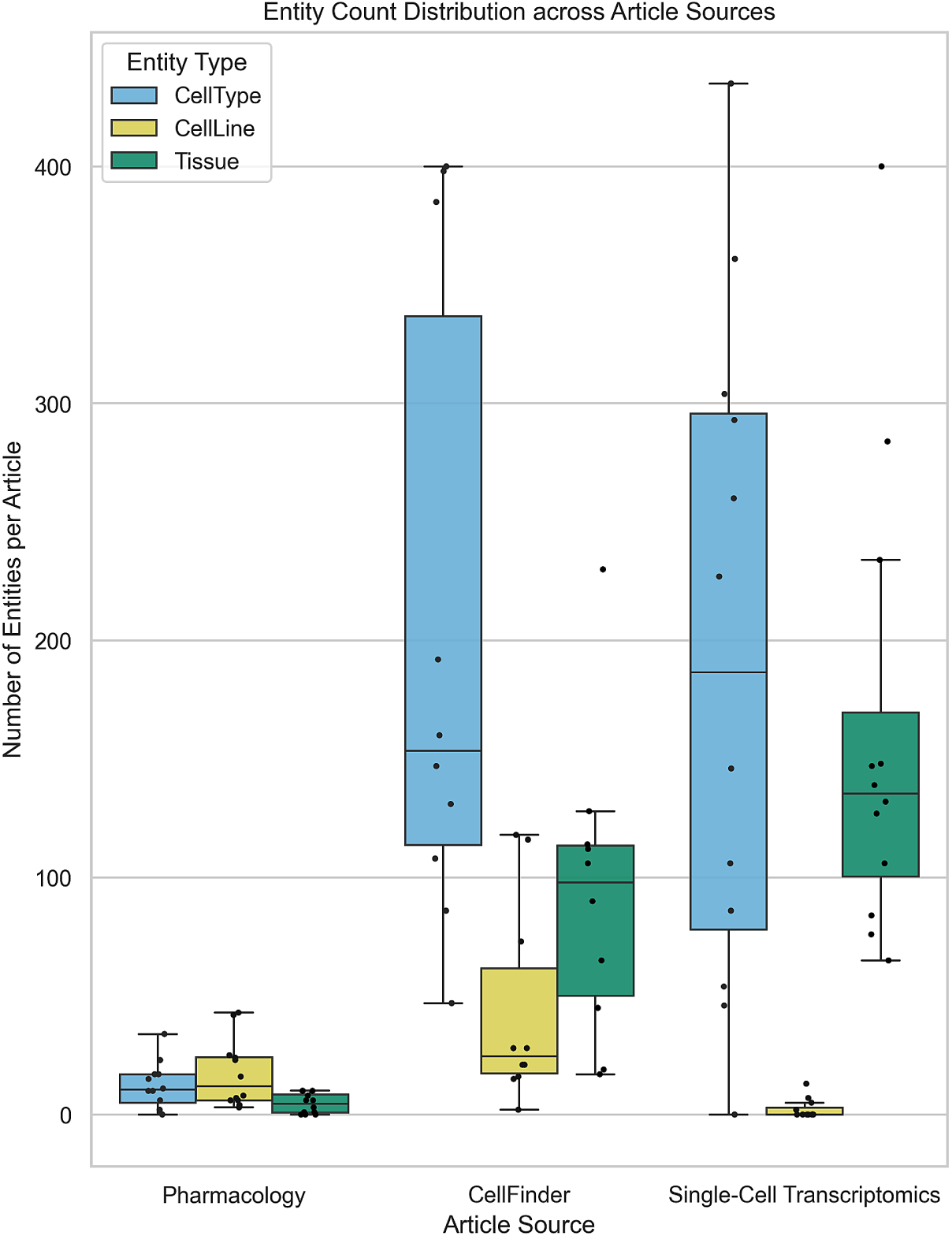
Entity type distribution by source group. Counts of all annotations, (including duplicate terms) of ‘Cell Type’, ‘Cell Line’, and ‘Tissue’ annotations within each of the three source groups – pharmacological papers, CellFinder papers, and single-cell transcriptomics papers – which constitute the CeLLaTe corpus.

**Supplementary Figure 1** presents the entity-type distributions of CeLLaTe, resolved to the level of individual articles rather than source-groups alone (with complete per-article text length and entity counts detailed in **Supplementary Table 1**). This per-article view confirms that the entity-type imbalances seen in the aggregated **Figure 2** are not driven by a handful of outlier articles, but are a consistent feature of each source group across nearly every article it contributes to CeLLaTe. CeLLaTe was assembled in successive rounds of curation, each drawing from a distinct source group – pharmacology papers, CellFinder, and single-cell transcriptomics papers – whose selection criteria are described in *Methods*. **Figure 3** shows how the entity type distribution varies across these source groups, reflecting the biological focus of each article set (e.g., single cell articles and CellFinder data are enriched for ‘*Cell Type*’ annotations, while pharmacological articles contribute a higher proportion of cell line mentions).

Variation exists in both the types of entities seen in different biomedical literature spaces and the vocabularies used when describing different entity types – ranging from standardised nomenclature, to contextually-defined, ambiguous entities.

The five most frequently annotated ‘*Cell Type*’ entity spans in CeLLaTe are as follows: ‘*hESCs*’, ‘*macrophages*’, ‘*hCNS-SC* ‘, ‘*hCNS-SCns*’ and ‘*stem cells*’-annotated 350, 147, 87, 79 and 76 times, respectively. ‘*Cell Type*’ terms vary from shorthand abbreviations to plain text, representing both specific cell populations and broader categories of cells, such as ‘*macrophages*’.

The most standardised nomenclature is seen in the ‘*Cell Line*’ entity type. Researchers typically refer to cell lines using rigid alphanumeric codes, due to the catalogued nature of experimental cell lines. The five most frequently annotated ‘*Cell line*’ terms are ‘*A431* ‘, ‘*HEK293* ‘, ‘*A549-BM5* ‘, ‘*HaCaT* ‘ and ‘*HPFs*’ – annotated 252, 177, 129, 123 and 106 times in the data, respectively. These demonstrate the requirement in research for cell lines to be explicitly defined for reproducibility, and as such the reduced lexical variation of how they appear in text.

The five most frequently annotated ‘*Tissue*’ terms are very recognisable: ‘*tumour* ‘, ‘*embryonic*’, ‘*lung* ‘, ‘*liver* ‘, ‘*myofiber* ‘-annotated 87, 62, 60, 57 and 53 times, respectively. However, overall more ambiguity is visible in ‘*Tissue*’ terms. Abbreviations like ‘*EBs*’ (annotated 52 times), out of the context of their surrounding texts, allow for little identification as describing ‘*embryoid bodies*’ when considered alone, illustrating how tissue mentions often rely on the surrounding text to provide context for resolution.

Full detail on the counts of the top 20 most-frequently annotated terms of each entity type in the CeLLaTe dataset are found in **Supplementary Table 2**.

## 2 Methods

### 2.1 Paper Selection

CeLLaTe was built through an iterative, expert-led curation process. While the dataset incorporates the existing CellFinder corpus (released under a CC BY-SA 3.0 data licence) as a starting point, the majority of CeLLaTe – 24 of the 34 full-text articles – was newly annotated specifically for this work. Additional articles were selected through continuous review of the representation of the three target entity types (‘*Cell Type*’, ‘*Cell line*’, and ‘*Tissue*’) across the growing dataset. New articles were added in rounds, grouped by literature source (pharmacological articles and articles focused on single-cell transcriptomics), with the aim of expanding representation across a wider range of topic areas and underrepresented entity types. Selecting from a variety of journals, alongside more recent (post-2020) articles, captured different writing styles while also reflecting recent advances in single-cell transcriptomics.

Papers reporting pharmacological assay data were sourced from the SQLite instance of ChEMBL 34.0, sourced from https://ftp.ebi.ac.uk/pub/databases/chembl/ChEMBLdb/releases/chembl_34/, via the chembl_34_sqlite.tar.gz file. The ASSAYS.DESCRIPTION field provides a manually curated free-text summary of each pharmacological or drug discovery assay, detailing assay conditions (e.g., cell line, target, organism), and is linked to its source publication via the ChEMBL DOCS table. To select ChEMBL-derived papers, the ASSAYS and DOCS tables were joined on matching DOC_IDs and filtered for assays with a populated ASSAYS.ASSAY_CELL_TYPE field, an ASSAYS.ASSAY_ORGANISM of ‘Homo sapiens’, and a DOCS.YEAR of post-2019. From the resulting data, we calculated the frequency of each ASSAYS.ASSAY_CELL_TYPE mention and used the 10 most- and 10 least-frequently recorded cell lines to retrieve their associated source papers. These candidate papers were then manually screened for suitability, selecting those with sufficient abundance of the CeLLaTe entity types for annotation.

Peer-reviewed articles describing single-cell transcriptomics experiments were selected for curation based on their broad coverage of a diverse range of tissues and cell types. Candidate papers were identified using two sources: the weekly compilation of new publications relevant to cellular genomics maintained by the Wellcome Sanger Institute Ashburner Library, and a curated collection of research publications compiled by the Open Targets consortium (available athttps://www.opentargets.org/publications). Single-cell transcriptomics is an area of active Open Targets-funded research, aimed at gaining insights into normal and pathological processes at cell–type–specific resolution for potential tissue targets in therapy development [10] [2], making the curated publication list from Open Targets a particularly valuable source of scientific text for both human health research and text mining. The identifiers of the selected single-cell transcriptomics papers are listed in **Supplementary Table 3**, alongside those of all other papers. All selected papers are published under an open-access licence, permitting text and data mining of the full text via Europe PMC [11].

### 2.2 Data pre-labelling

To assist in manual curation, a dictionary was created to tag potential annotations for review. This dictionary was created by merging two sources – a compiled term list from the BRENDA Tissue Ontology (BTO), [12] sourced via BioPortal [13] (releases/2021-10-26 Parsed, https://bioportal.bioontology.org/ontologies/BTO), and ChEMBL’s CELL_DICTIONARY, a table within ChEMBL cross-referencing two external ontologies: Cellosaurus [14] and Cell Line Ontology (CLO) [15] (available via database download or via its REST API, https://ftp.ebi.ac.uk/pub/databases/chembl/ChEMBLdb/releases/, https://www.ebi.ac.uk/chembl/api/data/cell_line/) [16]. For links to the code in which this dictionary was created, see *Data Availability*.

### 2.3 Refinement of annotation guidelines

To review the clarity of definitions described in the annotation guidelines, zero-shot entity annotations were produced using Claude 3.5 Sonnet [17], with the agent being instructed by the CeLLaTe annotation guidelines. These annotations were completed on the article PMC8809252, and were manually reviewed, highlighting gaps in the guideline definitions. Details on agent conversation, the SKILL file utilised to relay instructions to the agent and the accompanying python script produced by Claude are located at https://github.com/EuropePMC/OTAR3088/blob/main/.agent/skills/paper_annotation.

### 2.4 Annotation guidelines

‘*Cell types*’, ‘*cell lines*’ and ‘*tissues*’ as entity categories in scientific text can be interpreted through several overlapping terminologies, vocabularies, and ontologies. We annotated these entities in a way that would match entries across broad, overlapping families of classification schemes. The rationale is to make our annotated corpus as widely applicable as possible without being too imprecise in its scope. However, natural language possesses an inherent flexibility that permits variable degrees of vagueness or ambiguity when referencing anatomical entities. Moreover, experimental context and data interpretation often justify the creation of *ad hoc* combinations of simple, primitive categories as grouping terms.

Grouping terms are natural constituents of most terminologies and ontologies, and we therefore intend to capture such entities in our annotations. For example, the term ‘*epithelial cells*’ is broad enough to encompass dozens of more specific subtypes – from ‘*intestinal enterocytes’* to ‘*renal tubular epithelium’* – and functions as a grouping term in many ontologies such as the *Cell Ontology (CL*) [9]. Similarly, the grouping term ‘*immune cells’* spans ‘*lymphocytes’*, ‘*macrophages’*, and ‘*dendritic cells’* across multiple lineages, and appears routinely in abstracts without further qualification. At the level of anatomical entities, ‘*brain tissue*’ may refer loosely to any dissected neural material, while more precise terms such as ‘*hippocampal CA1 neurons’* or ‘*cerebellar Purkinje cells’* reflect a finer, context-dependent granularity. Cell lines add a further layer of complexity: ‘*HeLa cells’*, for instance, are derived from *cervical epithelium* but are frequently discussed in contexts entirely detached from their tissue of origin, illustrating how cell line nomenclature can diverge from anatomical or cell-type ontologies altogether.

To ensure high-precision term grounding and data extraction, we defined separate annotation categories for ‘cell type‘, ‘cell line’, and ‘tissue’, distinguishing between levels of biological organization and experimental contexts. This structural division prevents the conflation of lexically overlapping entities during text mining. For example, it prevents anatomical modifiers within complex cell type descriptions (e.g., ‘alveolar macrophages’ or ‘macrophages in the pulmonary alveoli’) from being misannotated as standalone ‘tissue’ entities.

#### 2.4.1 Definition of the annotated entity type ‘cell type’

The entity type ‘*cell type*’ is defined as *in vivo* cell types constituting the anatomical entities of *Metazoan* organisms (*NCBITaxon:33208*), classifiable as subclasses of ‘*CL:0000000 cell* ‘ in the *Cell Ontology*. This category encompasses any classification scheme applied to the physical entities biologists refer to as cells, including classifications based on morphology, size, histological staining properties, tissue of origin, developmental stage, or physiological-/ transcriptional-/ ‘other’ cell states.

Cell states – defined here as cells at a particular stage of one or more biological processes, including those characterised by a distinct transcriptional profile or gene expression signature – are treated as subcategories of cell types for the purposes of entity recognition. When annotating cell type entities, the full descriptive phrase identifying or distinguishing a population of cells should be captured, including all relevant adjectives and modifiers. Representative annotation examples include: ‘*CD4+ T cells*’, ‘*Th17 cells*’, ‘*T cells*’, *’neutrophils*’, ‘*neurons*’.

Terminologies, vocabularies and ontologies of cell types include, but are not limited to the following list of resources. Any term referencing distinct cell populations would fall under our definition of ‘*cell type*’.

- Cell Ontology (CL) [9] – available at https://www.ebi.ac.uk/ols4/ontologies/cl
- Experimental Factor Ontology (EFO) [18] – CL_0000000 branch: https://www.ebi.ac.uk/ols4/ontologies/efo/classes/http%253A%252F%252Fpurl.obolibrary.org%252Fobo%252FCL_0000000
- Provisional Cell Ontology (PCL) – available at https://www.ebi.ac.uk/ols4/ontologies/pcl
- Medical Subject Headings (MeSH Concepts and synonyms, MeSH TopicalDescriptors) – available at https://meshb.nlm.nih.gov/
- NCI Thesaurus – NCIT:C12508 Cell branch: https://www.ebi.ac.uk/ols4/ontologies/ncit/classes/http%253A%252F%252Fpurl.obolibrary.org%252Fobo%252FNCIT_C12508
- Wikipedia – https://en.wikipedia.org/wiki/Cell_type
- SNOMED CT – https://www.ebi.ac.uk/ols4/ontologies/snomed

#### 2.4.2 Definition of the annotated entity type ‘cell line’

The entity type ‘*cell line*’ is defined as *immortalised cultured cell lines* (*CLO:0000019*) derived from *Metazoan* organisms (*NCBITaxon:33208*), corresponding to *cultured cells (CL:0000010)* both with an immortal phenotype allowing unlimited number of passages within some practical limits, but also other types of cultured cells, *e.g.* primary cells or cell lines, if authors refer to those as such. When annotating ‘*cell line*’ entities, the full descriptive phrase identifying or distinguishing a given cell line should be captured, including relevant adjectives and modifiers. Representative annotation examples include: ‘*MCF-7’, ‘HeLa’,* and *’HepG2’*.

Catalogues, terminologies, vocabularies and ontologies of cell lines include, but are not limited to the following list of resources. Any term referencing a cell line in the following, or similar, resources would fall under our definition of *’cell line’*.

- American Type Culture Collection (ATCC, https://www.atcc.org/)
- Cellosaurus [14], Cell line encyclopedia – available at https://www.cellosaurus.org
- Cell Line Ontology (CLO) [15]

#### 2.4.3 Definition of the annotated entity type ‘tissue’

The entity type ‘*tissue’* is defined as supra-cellular anatomical entities – encompassing anatomical structures, body substances, boundaries, and spatial regions – derived from organisms within the taxon *Metazoa* (*NCBITaxon:33208*). This definition is intentionally broad, capturing all levels of anatomical organisation including tissues, organs, organ systems, and other anatomical structures or body compartments. The supra-cellular scope distinguishes tissue entities from constituent cell type entities, as they represent a higher order of biological organisation comprising cells and connective tissues collectively. Critically, ‘*tissue’* in this context primarily refers to the anatomical site of origin rather than to physical specimens.

When annotating ‘*tissue*’ entities, the full descriptive phrase identifying or distinguishing a set of anatomical entities should be captured, including relevant adjectives and modifiers. Certain lexical entities that include anatomical terms are explicitly excluded from this entity type. This is the case when they form part of a compositionally distinct entity. Examples include but not limited to anatomical terms embedded within disease names (*e.g., ‘lung cancer’, ‘lung adenocarcinoma’*), biological process names (*e.g., ‘heart contraction’*), or named resources and databases (*e.g., ‘The Human Lung Cell Atlas’*). These instances are not to be annotated as ‘*tissue*’ entities.

Terminologies, vocabularies and ontologies of anatomical entities include, but are not limited to the following list of resources. Any anatomical term referencing supra-cellular entities, anatomical volumes or spaces would fall under our definition of *’tissue’*.

- Current anatomy textbooks and atlases, meaning those currently accepted in anatomy teaching or used as research references.
- Uberon multi-species anatomy ontology [19] - available at https://www.ebi.ac.uk/ols4/ontologies/uberon
- Experimental Factor Ontology (EFO)-EFO:0000786 anatomy basic component branch
- Medical Subject Headings (MeSH Concepts and synonyms, MeSH TopicalDescriptors)-available at https://meshb.nlm.nih.gov
- Terminologia Anatomica (TA; a standard by the International Federation of Associations of Anatomists)-available at https://ta2viewer.openanatomy.org/
- NCI Thesaurus-NCIT:C12219 Anatomic Structure, System, or Substance branch
- Foundational Model of Anatomy Ontology (FMA) [20]-available at https://www.ebi.ac.uk/ols4/ontologies/fma
- Wikipedia-https://en.wikipedia.org/wiki/Anatomy
- SNOMED CT-https://www.ebi.ac.uk/ols4/ontologies/snomed

#### 2.4.4 Excluded vague or ambiguous entities

Scientific text often contains vague or ambiguous mentions of cell populations that broadly correspond to cell or tissue types, or an arbitrary combination of specific and generic terms. Greater specificity in cell and tissue types allows for the extraction of more precise information during text mining.

Some descriptors of terms overlapping the definitions of *’cell type’* and *’tissue’* above are too vague to carry sufficiently specific information on the given entities. Explicitly defining the term ‘*vague*’ serves two purposes – it provides clarity as to what should be annotated, and it defines the boundary of the dataset, producing data that is consistent and suited to the downstream use of model training. Many renditions of the CeLLaTe dataset were produced with alterations made to the annotation guidance of these ‘*vague*’ terms, illustrating the difficulty in reasoning with such ambiguity. It should be noted that the vague examples, described below, were not included in CeLLaTe final.

- **’vague tissue’**: A subtype of *’tissue’* (as defined above) that encompasses too wide a range of tissues, anatomical entities, or structures to be useful for the annotation of experimental data used in ML model production or in knowledge bases. It may or may not be clear which specific anatomical entity a *’vague tissue’* mention refers to within the broader context of the source text. Regardless, outside that specific context, these terms remain highly unspecific.

– Examples of identified text spans of this type include: *’non-lymphoid tissues’*, *’diseased tissue’*.

- **’vague cell type’**: A *’cell type’* (as defined above) that maps to an overly broad category, making it too non-specific to be used for the annotation of experimental data used in ML model production or in knowledge bases. It may or may not be clear which specific cell category a *’vague cell type’* refers to within the broader context of the source text; regardless, outside that specific context, these terms remain highly unspecific.

– Examples of identified text spans of this type include: *’cells’*, *’infected cells’*, *’control cells’*.

- **’vague cell line’**: A *’cell line’* (as defined above) that maps to an overly broad category, making it too non-specific to be used for the annotation of experimental data used in ML model production or in knowledge bases. It may or may not be clear which specific cell line a *’vague cell type’* refers to within the broader context of the source text; regardless, outside the specific context of the source text, these terms remain highly unspecific.

– Examples of identified text spans of this type include: *’cell lines’*, *’healthy cell lines’*, *’patient cell lines’*.

Additional examples of vague or ambiguous entities can be found in the table ‘vague_entity_examples.tsv’ (available at https://europepmc.github.io/OTAR3088/vague_entity_examples.tsv).

The annotation guidelines described in this text are openly available in the OTAR3088 project GitHub space, available at: https://github.com/EuropePMC/OTAR3088/blob/main/docs/annotation_guidelines.md.

### 2.5 Annotation in Label Studio

Annotations were carried out in the Label Studio web interface [21]. Pre-annotated texts were uploaded for curation in a Label Studio compliant JSON format (detailed in the *Data Records* section). Reviewers added, edited and removed annotations of different entity types in Label Studio, before outputting results to JSON or TSV files. **Figure 4A** shows the configuration of the labelling interface in Label Studio – this customisable snippet defines the label types an annotator can use. These labels are then visible in the user interface, shown in **Figure 4B**.

**Figure 4.**
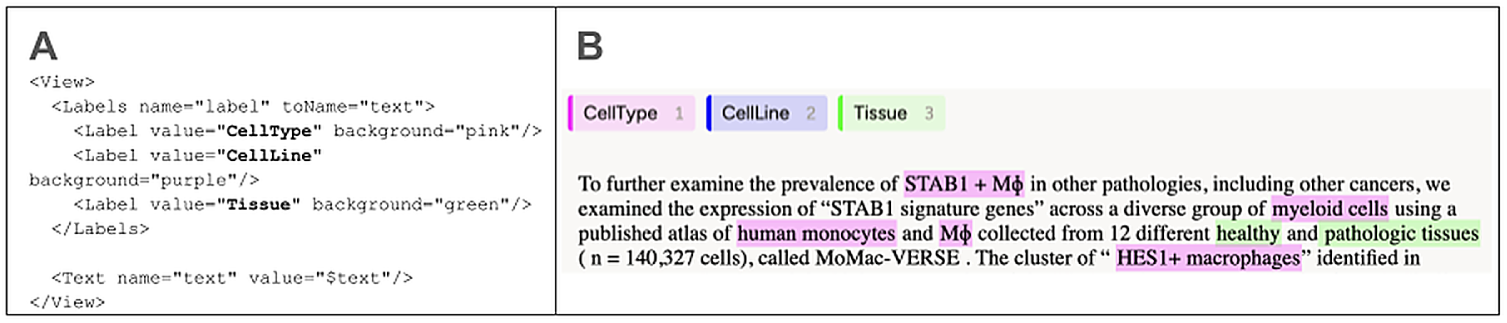
4A. The Label studio XML instance configuration, detailing how entity labels should appear in-platform for a user. **4B** A screenshot of the Label Studio interface, demonstrating how spans of annotations for different entity types appear for users.

### 2.6 Inter-annotator agreement

Inter-annotator agreement (IAA) was calculated between two annotators across two full-text articles, PMC10287567 [22] and PMC12133578 [23], comprising 772 and 509 sentences respectively, with 842 total entity spans (**Supplementary Table 4**). The two articles span distinct biological contexts – immune-epithelial networks in celiac disease and an integrated lung cell atlas – ensuring that agreement was tested across varied cell type, tissue, and cell line terminology rather than a narrow scientific domain.

#### 2.6.1 Cohen’s Kappa coefficient (kappa)

The Cohen’s Kappa coefficient (*κ*) determines the degree of agreement between two annotators while accounting for the likelihood that they may agree purely by random chance. This requires calculating the Observed Agreement (*p*_0_) (the proportion of items on which the two annotators assigned the same label) and the Chance Agreement (*p_e_*) (the probability that the annotators would agree by chance alone, based on their individual label distributions).

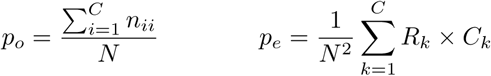

Where:

*C* = Total number of categories or labels.

*R_k_* = Total times Annotator A assigned category *k* (Row marginal total).

*C_k_* = Total times Annotator B assigned category *k* (Column marginal total).

*N* = Total number of annotated items.

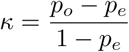

The resulting *κ* value is interpreted against the Landis & Koch (1977) scale [24], which classifies values of 0.81 and above as ‘almost perfect agreement’.

CeLLaTe achieves a *κ* of 0.925 on the Landis & Koch (1977) scale.

## 3 Data records

CeLLaTe is hosted on Hugging Face, alongside corresponding raw and auxiliary datasets, namely, the dictionary used to pre-tag text to aid curation. Historical data – early datasets produced during the infancy of CeLLaTe – are listed in the project’s ‘Datasets Archive’ collection for transparency, but are not detailed in this article.

### 3.1 Raw annotation files

Annotation data were exported from Label Studio in format (specifics detailed in **Supplementary Figure 2**). Each entry in this file relates to an annotation task and contains the fields listed below. Note that certain fields are only relevant in Label Studio when a ML model is used to annotate text, rather than a human annotator. Indeed, multiple data modalities can be input into the Label Studio platform (e.g. text, image, audio).

### 3.2 Formatted data

Annotated papers were formatted from the Label Studio output JSON into a NER model-ready format, IOB. IOB describes the ‘inside’ (I), ‘outside’ (O) and ‘beginning’ (B) of annotation spans, with entity types declared by name within these tags. **Table 1** details an example of the IOB format.

**Table 1.**
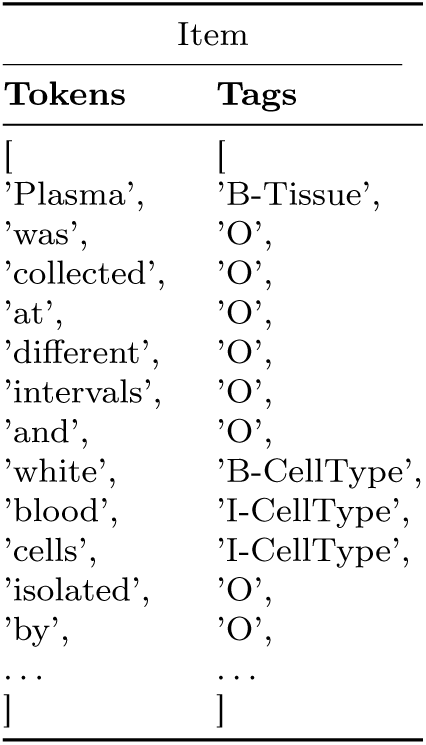
Example token and tag pairs in IOB (Inside – Outside – Beginning) format.

### 3.3 Pre-annotation dictionary

The dictionary used to pre-tag terms is a simple TSV file with two columns: ‘term’ (the string of text) and ‘label’ (the corresponding entity type).

## 4 Technical Validation

Creation of the CeLLaTe dataset involved a paper selection process designed to ensure representative data coverage. **Supplementary Table 3** details the range of journals in which the annotation source texts were published.

### 4.1 Adherence to annotation guidelines

Quality of the CeLLaTe annotations was ensured through strict alignment to the annotation guidelines defined in this paper by two expert curators (authors R.S and C.A.W.), each experienced in the subject areas of the texts being annotated. As previously described, the IAA *κ* was calculated to be 0.925. This is consistent with the annotation guidelines being followed closely by both curators, and reflects the clarity and precision with which those guidelines were defined.

### 4.2 Format correctness

Hosting CeLLaTe on Hugging Face in the interoperable IOB format provides a centralised, accessible resource for all CeLLaTe data. The platform’s automated pipeline successfully parsed and converted the CeLLaTe data to PARQUET file format, confirming the structural validity of the data. As a result, users can load CeLLaTe into Python workflows via the Hugging Face ‘datasets’ package – an example use case here would be for the fine-tuning of a pre-trained classifier model such as PubMedBERT [25].

## 5 Data Availability

All data is openly available in the OTAR3088 HuggingFace project space, https://huggingface.co/OTAR3088. Collections of data relating to CeLLaTe are as follows:

• CeLLaTe raw data

– https://huggingface.co/collections/OTAR3088/cellate-raw-data

- CeLLaTe Datasets

– https://huggingface.co/collections/OTAR3088/cellate-datasets

- CeLLaTe Data Curation

– https://huggingface.co/collections/OTAR3088/cellate-data-curation

In addition, the CeLLaTe dataset can be sourced from Zenodo - https://doi.org/10.5281/zenodo.23809205

**Table 2** details the locations and contents of the files output from manual curation tasks in Label Studio - the raw JSON outputs from annotation work. These data are stored under the collection ‘CeLLaTe Raw Data’ in the OTAR3088 Hugging Face project space. No equivalent collection exists for the CellFinder dataset, as this was a pre-annotated, externally-sourced dataset.

**Table 2.** Locations of annotation outputs for the manually-curated section of CeLLaTe, described by their respective HuggingFace paths and file formats.

| **Dataset** | **Hugging Face path** | **Description** | **PMCIDs** |
|---|---|---|---|
| ’Pharmacology’ articles | https://huggingface.co/datasets/OTAR3088/chEMBL_assay_desc-raw | TSV output of annotations in line with CeLLaTe annotation guidelines | PMC1208170, PMC10442740, PMC11075828, PMC11419360, PMC11641291, PMC11699618, PMC12072392, PMC12101583, PMC12105127, PMC12115102, PMC12118871, PMC12141184 |
| ’Single-cell transcriptomics’ articles | https://huggingface.co/datasets/OTAR3088/single-cell_raw | Zipped raw JSON outputs of annotations in line with CeLLaTe guidelines | PMC8809252, PMC10287567, PMC11116453, PMC11578878, PMC12081310, PMC12116388, PMC12133578, PMC12256823, PMC12396968, PMC12408821, PMC12435838, PMC12479362 |

**Table 3** describes the source and processing of downstream files derived from the raw data. The ‘Name’ column details the dataset name along with the Hugging Face ‘Collection’ in which the dataset is stored - collections in Hugging Face allow for easier viewing of sets of related data. Source-data citations are included where appropriate.

**Table 3.** Details of processed CeLLaTe data and their respective sources.

| **Name** | **Source(s)** | **Format** | **Citation** |
|---|---|---|---|
| OTAR3088/CellTissue-dict<br>*Collection: ‘CeLLaTe Data Curation’* | BRENDA ontology flattened, sourced from BioPortal. Experimental Factor Ontology (EFO), Cell Line Ontology (CLO), Cell Ontology (CL), Cellosaurus. | TSV. Headers: ‘term’, ‘label’ | Sarntivijai et al. 2014 [15], Malone et al. 2010 [18], Bairoch, 2018 [14], Vendetti et al. 2025 [26], Diehl et al. 2016 [27] |
| OTAR3088/cellfinder-all<br>*Collection: ‘CeLLaTe Data Curation’* | Original: https://www.informatik.hu-berlin.de/de/forschung/gebiete/wbi/resources/cellfinder/ | Parquet / IOB.<br>Sentences (string of text),<br>entities (annotated text + spans),<br>file_id (PMCID),<br>ner (IOB formatted annotation ‘tags’) | Stachelscheid et al. 2014 [3] |

## 6 Code Availability

Code relating to the production of the CeLLaTe dataset is found in the OTAR3088 GitHub repository https://github.com/EuropePMC/OTAR3088/tree/main/Data_mining. Directories relevant are:

- labelstudio_e2e
- chembl_sql/cell_line
- CeLLaTe

An explanation of these directories is listed in **Table 4**.

**Table 4.** An explanation of code relating to the CeLLaTe dataset. Code can be found in the ‘Data_mining’ directory of the ‘OTAR3088’ Github repository.

| **Directory** | **Relevant Data** | **Links to files** | **Brief explanation** |
|---|---|---|---|
| .../chembl_sql_cell_line | ChEMBL-derived articles<br>Pre-annotation dictionary | cell_line_chembl_extraction.py | SQLite queries used to extract assay description data, and the ChEMBL CELL dictionary. |
|  |  | cell_line_papers.py | Gathering papers linked to the most- and least-referenced cell lines in the ChEMBL assay descriptions table (SQLite), for selection of suitable literature for annotation. |
|  |  | chembl_sql_utils.py | Collection of util functions relating to querying ChEMBL SQLite database. |
| .../labelstudio_e2e | All | annotation_filtering.py | Early review of the annotations in the CellFinder dataset, comparing ‘Anatomy’ annotations to ‘Tissue’ dictionary annotations. |
|  |  | labelstudio_e2e.py | Text formatting for ingestion into Label Studio. Aggregate input dictionaries so multiple are annotated in one run. Selected PMCIDs are parsed, annotated with pre-annotation dictionary, and written to Label Studio JSON format. |
| .../CeLLaTe | All | cellate_final.ipynb | Production of an un-edited, whole version of CeLLaTe – detail described above. |
|  |  | cellfinder_clean.ipynb | Reformatting of CellFinder to better serve our use case – dropping entity types and certain terms that did not comply with our annotation rules. |
|  |  | data_stat_figs.ipynb | Notebook contains all code relating to stats and figure creation for this manuscript. |
|  |  | map_sentences_to_pmcids.py | Script takes local ‘cellate_all’ file and maps source PMCIDs to sentences, writing to file. Used in production of figures for this manuscript. |

Processing into the final IOB format is found at https://github.com/EuropePMC/OTAR3088/blob/main/Data_mining/CeLLaTe/cellate_final.ipynb, with this Jupyter notebook describing the path taken through renditions of the dataset.

## 7 Author Contributions

Conceptualisation, B.Z.; methodology, C.A.W., A.M.R., R.S., S.T., M.H. and B.Z.; software, C.A.W. and A.M.R.; validation, C.A.W., A.M.R., and R.S.; formal analysis, A.M.R.; investigation, C.A.W., A.M.R., and R.S.; resources, C.A.W. and R.S.; data curation, C.A.W. and R.S.; writing—original draft preparation, C.A.W.; writing—review and editing, all authors; visualisation, C.A.W.; supervision, B.Z., M.H., M.J., A.V., and S.T.; project administration, B.Z., M.H., and N.O.B. All authors have read and agreed to the submitted version of the manuscript.

## 9 Acknowledgements

We wish to thank David Ochoa, Ellen McDonagh, Vivien Ho, and Tobi Alegbe for their critical feedback throughout these works, as well as Melanie Vollmar for her technical assistance during the infancy of this project. The authors used artificial intelligence tools (Gemini by Google and Claude by Anthropic) for the review of manuscript grammar and clarity, along with rendering of tables in Supplementary information. Authors take full responsibility for the integrity of all data outputs and the content of this manuscript.

