## Supplementary info for "CeLLaTe: an expert-annotated corpus of cell types, cell lines, and tissues in biomedical literature"

[*] Corresponding author: bzdrazil@ebi.ac.uk

**Table S1.** *A breakdown of characteristics relating to each article in the final CeLLaTe dataset. Article size, source and individual entity type counts are detailed. Corresponding Hugging Face data is findable at:* `https://huggingface.co/datasets/OTAR3088/CeLLaTe_stats`

| PMCID | DOI | Source | Entity Types | Sents | Ann. Sents | Ann. Total | Tissue | Cell Type | Cell Line |
|---|---|---|---|---|---|---|---|---|---|
| PMC10442740 | 10.3390/plants14101459 | Pharmacology | CellType, CellLine, Tissue | 38 | 19 | 34 | 10 | 17 | 7 |
| PMC11075828 | 10.1080/15384047.2025.2508535 | Pharmacology | CellType, CellLine, Tissue | 78 | 13 | 15 | 1 | 10 | 4 |
| PMC11419360 | 10.1038/s41467-025-59578-5 | Pharmacology | CellType, CellLine, Tissue | 100 | 15 | 17 | 1 | 10 | 6 |
| PMC11641291 | 10.1371/journal.ppat.1012172 | Pharmacology | CellType, CellLine, Tissue | 64 | 42 | 65 | 8 | 34 | 23 |
| PMC11699618 | 10.3892/br.2023.1644 | Pharmacology | CellType, CellLine, Tissue | 72 | 21 | 36 | 10 | 23 | 3 |
| PMC12072392 | 10.1007/s44446-025-00018-2 | Pharmacology | CellType, CellLine, Tissue | 116 | 43 | 66 | 6 | 17 | 43 |
| PMC12081701 | 10.1371/journal.pone.0323974 | Pharmacology | CellLine, CellType | 101 | 9 | 10 | 0 | 2 | 8 |
| PMC12101583 | 10.1186/s12906-025-04920-z | Pharmacology | CellType, CellLine, Tissue | 43 | 21 | 45 | 6 | 15 | 24 |
| PMC12105127 | 10.3390/ijms26094398 | Pharmacology | CellLine | 84 | 21 | 25 | 0 | 0 | 25 |
| PMC12115102 | 10.1016/j.isci.2024.111470 | Pharmacology | CellLine, Tissue | 96 | 35 | 53 | 10 | 1 | 42 |
| PMC12118871 | 10.3390/ijms252312877 | Pharmacology | CellType, CellLine, Tissue | 59 | 19 | 30 | 3 | 11 | 16 |
| PMC12141184 | 10.1371/journal.ppat.1012083 | Pharmacology | CellLine, CellType | 57 | 12 | 12 | 0 | 6 | 6 |
| PMC10287567 | 10.1038/s41588-025-02182-6 | Single-cell transcriptomics | CellType, Tissue | 681 | 134 | 333 | 106 | 227 | 0 |
| PMC11116453 | 10.1038/s41586-024-08172-8 | Single-cell transcriptomics | CellType, Tissue | 348 | 189 | 451 | 147 | 304 | 0 |
| PMC11578878 | 10.1038/s41591-023-02327-2 | Single-cell transcriptomics | CellType, Tissue | 400 | 115 | 222 | 76 | 146 | 0 |
| PMC12081310 | 10.1016/j.cell.2021.12.018 | Single-cell transcriptomics | CellType, CellLine, Tissue | 337 | 100 | 261 | 148 | 106 | 7 |
| PMC12116388 | 10.1038/s41590-025-02267-8 | Single-cell transcriptomics | CellType, CellLine, Tissue | 258 | 98 | 199 | 132 | 54 | 13 |
| PMC12133578 | 10.1172/jci168962 | Single-cell transcriptomics | CellType, Tissue | 361 | 181 | 377 | 84 | 293 | 0 |

*Continued on next page*

| PMCID | DOI | Source | Entity Types | Sents | Ann. Sents | Ann. Total | Tissue | Cell Type | Cell Line |
| --- | --- | --- | --- | --- | --- | --- | --- | --- | --- |
| PMC12256823 | 10.1038/s44303-025-00090-2 | Single-cell transcriptomics | CellType, CellLine, Tissue | 348 | 60 | 116 | 65 | 46 | 5 |
| PMC12396968 | 10.1038/s41590-025-02241-4 | Single-cell transcriptomics | CellType, Tissue | 411 | 197 | 719 | 284 | 435 | 0 |
| PMC12408821 | 10.1016/j.ajhg.2025.04.016 | Single-cell transcriptomics | Tissue | 337 | 192 | 400 | 400 | 0 | 0 |
| PMC12435838 | 10.1038/s42255-025-01293-y | Single-cell transcriptomics | CellType, CellLine, Tissue | 202 | 135 | 322 | 234 | 86 | 2 |
| PMC12479362 | 10.1038/s41590-025-02146-2 | Single-cell transcriptomics | CellType, Tissue | 346 | 179 | 387 | 127 | 260 | 0 |
| PMC8809252 | 10.1038/s41467-024-48700-8 | Single-cell transcriptomics | CellType, Tissue | 685 | 222 | 500 | 139 | 361 | 0 |
| PMC1160574 | 10.1186/1471-213x-5-26 | CellFinder | CellType, CellLine, Tissue | 103 | 82 | 326 | 106 | 147 | 73 |
| PMC1315352 | 10.1371/journal.pcbi.0030196 | CellFinder | CellType, CellLine, Tissue | 115 | 54 | 159 | 45 | 86 | 28 |
| PMC1462997 | 10.1371/journal.pone.0001644 | CellFinder | CellType, CellLine, Tissue | 236 | 178 | 541 | 128 | 398 | 15 |
| PMC1523200 | 10.1186/1742-4690-3-24 | CellFinder | CellType, CellLine, Tissue | 228 | 88 | 366 | 90 | 160 | 116 |
| PMC1802744 | 10.1111/j.1474-9726.2007.00286.x | CellFinder | CellType, CellLine, Tissue | 168 | 70 | 217 | 65 | 131 | 21 |
| PMC1885650 | 10.1093/nar/gkm108 | CellFinder | CellType, CellLine, Tissue | 143 | 28 | 80 | 17 | 47 | 16 |
| PMC2041973 | 10.1186/1471-2164-8-478 | CellFinder | CellType, CellLine, Tissue | 420 | 162 | 630 | 112 | 400 | 118 |
| PMC2063610 | 10.1371/journal.pmed.0020161 | CellFinder | CellType, CellLine, Tissue | 257 | 181 | 617 | 230 | 385 | 2 |
| PMC2211323 | 10.1186/1471-213x-6-20 | CellFinder | CellType, CellLine, Tissue | 255 | 89 | 148 | 19 | 108 | 21 |
| PMC2238795 | 10.1186/1471-2164-8-46 | CellFinder | CellType, CellLine, Tissue | 253 | 136 | 334 | 114 | 192 | 28 |

**Table S2.** *Frequencies of the top 20 most-frequently annotated terms for each of the CeLLaTe entity types, listed as ‘Term’ and ‘Count’.*

| # | **Cell Type** | | **Cell Line** | | **Tissue** | |
|---|---|---|---|---|---|---|
| | **Term** | **Count** | **Term** | **Count** | **Term** | **Count** |
| 1 | hESCs | 350 | A431 | 252 | tumour | 87 |
| 2 | macrophages | 147 | HEK293 | 177 | embryonic | 62 |
| 3 | hCNS-SC | 87 | A549-BM5 | 129 | lung | 60 |
| 4 | hCNS-SCns | 79 | HaCaT | 123 | liver | 57 |
| 5 | stem cells | 76 | HPFs | 106 | myofiber | 53 |
| 6 | hNSCs | 71 | HeLa | 91 | EBs | 52 |
| 7 | NPs | 70 | CEM/D128K | 87 | blood | 48 |
| 8 | fibroblasts | 66 | Caco-2 | 81 | skin | 47 |
| 9 | neurons | 58 | CHO-K1 | 80 | myogenic | 47 |
| 10 | T cells | 55 | CHO-S | 73 | kidney | 45 |
| 11 | KCs | 52 | CEM | 62 | human kidney | 39 |
| 12 | B cells | 49 | A549-Parental | 60 | neural | 38 |
| 13 | hES | 49 | CEMSS/D128K | 45 | neuronal | 37 |
| 14 | myofibroblasts | 46 | 293T | 42 | lungs | 31 |
| 15 | satellite cells | 45 | HUES6 | 42 | brain | 30 |
| 16 | CD34 cells | 43 | Cyt-ES | 41 | lymphatics | 29 |
| 17 | monocytes | 40 | MCF-7 | 39 | spleen | 24 |
| 18 | hES cells | 40 | HeLa cells | 37 | JEJ | 23 |
| 19 | myofibers | 37 | L929 | 35 | skeletal | 23 |
| 20 | ESCs | 34 | A549 | 34 | glomeruli | 21 |

**Table S3.** *Europe PMC articles sourced for manual curation in the creation of the CeLLaTe dataset. PubMed Central ID, topical area of the publication, journal name, and article publication year are listed, respectively.*

| PMCID | DOI | Article topic / source | Journal Name | Year |
| --- | --- | --- | --- | --- |
| PMC12115102 | https://doi.org/10.3390/plants14101459 | Pharmacology | Plants | 2025 |
| PMC12101583 | https://doi.org/10.1080/15384047.2025.2508535 | Pharmacology | Cancer Biology & Therapy | 2025 |
| PMC12081701 | https://doi.org/10.1038/s41467-025-59578-5 | Pharmacology | Nature Communications | 2025 |
| PMC11075828 | https://doi.org/10.1371/journal.ppat.1012172 | Pharmacology | PLoS Pathogens | 2024 |
| PMC10442740 | https://doi.org/10.3892/br.2023.1644 | Pharmacology | Biomedical Reports | 2023 |
| PMC12141184 | https://doi.org/10.1007/s44446-025-00018-2 | Pharmacology | Saudi Pharmaceutical Journal | 2025 |
| PMC12118871 | https://doi.org/10.1371/journal.pone.0323974 | Pharmacology | PLoS One | 2025 |
| PMC12105127 | https://doi.org/10.1186/s12906-025-04920-z | Pharmacology | BMC Complementary Medicine and Therapies | 2025 |
| PMC12072392 | https://doi.org/10.3390/ijms26094398 | Pharmacology | International Journal of Molecular Sciences | 2025 |
| PMC11699618 | https://doi.org/10.1016/j.isci.2024.111470 | Pharmacology | Iscience | 2024 |
| PMC11641291 | https://doi.org/10.3390/ijms252312877 | Pharmacology | International Journal of Molecular Sciences | 2024 |
| PMC11419360 | https://doi.org/10.1371/journal.ppat.1012083 | Pharmacology | PLoS Pathogens | 2024 |
| PMC12081310 | https://doi.org/10.1038/s41588-025-02182-6 | Single-cell transcriptomics | Nature Genetics | 2025 |
| PMC11578878 | https://doi.org/10.1038/s41586-024-08172-8 | Single-cell transcriptomics | Nature | 2024 |
| PMC10287567 | https://doi.org/10.1038/s41591-023-02327-2 | Single-cell transcriptomics | Nature Medicine | 2023 |
| PMC8809252 | https://doi.org/10.1016/j.cell.2021.12.018 | Single-cell transcriptomics | Cell | 2022 |
| PMC12479362 | https://doi.org/10.1038/s41590-025-02267-8 | Single-cell transcriptomics | Nature Immunology | 2025 |
| PMC12435838 | https://doi.org/10.1172/jci168962 | Single-cell transcriptomics | The Journal of Clinical Investigation | 2025 |
| PMC12408821 | https://doi.org/10.1038/s44303-025-00090-2 | Single-cell transcriptomics | Npj Imaging | 2025 |
| PMC12396968 | https://doi.org/10.1038/s41590-025-02241-4 | Single-cell transcriptomics | Nature Immunology | 2025 |
| PMC12256823 | https://doi.org/10.1016/j.ajhg.2025.04.016 | Single-cell transcriptomics | American Journal of Human Genetics | 2025 |
| PMC12116388 | https://doi.org/10.1038/s42255-025-01293-y | Single-cell transcriptomics | Nature Metabolism | 2025 |
| PMC12133578 | https://doi.org/10.1038/s41590-025-02146-2 | Single-cell transcriptomics | Nature Immunology | 2025 |

*Continued on next page*

| **PMCID** | **DOI** | **Article topic / source** | **Journal Name** | **Year** |
| --- | --- | --- | --- | --- |
| PMC11116453 | https://doi.org/10.1038/s41467-024-48700-8 | Single-cell transcriptomics | Nature Communications | 2024 |
| PMC1315352 | https://doi.org/10.1186/1471-213x-5-26 | CellFinder | BMC Developmental Biology | 2005 |
| PMC2041973 | https://doi.org/10.1371/journal.pcbi.0030196 | CellFinder | PLoS Comput Biology | 2007 |
| PMC2238795 | https://doi.org/10.1371/journal.pone.0001644 | CellFinder | PLoS One | 2008 |
| PMC1462997 | https://doi.org/10.1186/1742-4690-3-24 | CellFinder | Retrovirology | 2006 |
| PMC2063610 | https://doi.org/10.1111/j.1474-9726.2007.00286.x | CellFinder | Aging Cell | 2007 |
| PMC1885650 | https://doi.org/10.1093/nar/gkm108 | CellFinder | Nucleic Acid Research | 2007 |
| PMC2211323 | https://doi.org/10.1186/1471-2164-8-478 | CellFinder | BMC Genomics | 2007 |
| PMC1160574 | https://doi.org/10.1371/journal.pmed.0020161 | CellFinder | PLoS Medicine | 2005 |
| PMC1523200 | https://doi.org/10.1186/1471-213x-6-20 | CellFinder | BMC Dev Biology | 2006 |
| PMC1802744 | https://doi.org/10.1186/1471-2164-8-46 | CellFinder | BMC Genomics | 2007 |

**Table S4.** *Text length and annotation counts of the full-text articles which were used for the calculation of Inter-Annotator Agreement (IAA) scores.*

| PMCID | DOI | Source | Entities | Sents | Ann. Sents | Ann. Total | Tissue | Cell Type | Cell Line |
| --- | --- | --- | --- | --- | --- | --- | --- | --- | --- |
| PMC10287567 | 10.1038/s41591-023-02327-2 | IAA | CellType, Tissue | 772 | 216 | 431 | 103 | 249 | 0 |
| PMC12133578 | 10.1038/s41590-025-02146-2 | IAA | CellType, Tissue | 509 | 145 | 411 | 89 | 321 | 0 |

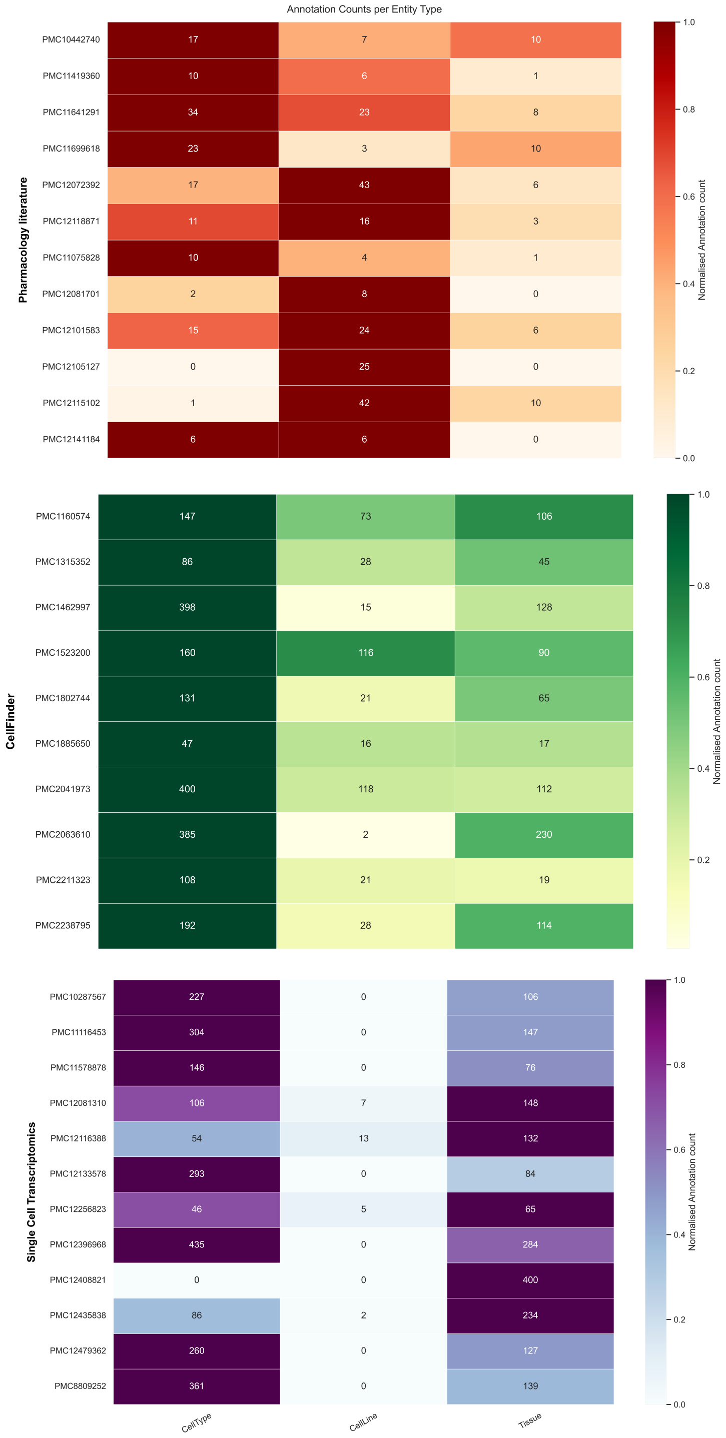

**Figure S1.** *An overview of the raw counts for each entity type in CeLLaTe, per entity type. Individual article annotation counts per article are displayed along each row, with article identifiers (PMCIDs) being sectioned by their source group. Counts within the cells are raw annotation counts, with colour grading representing the normalised value of these annotation counts - normalised between 0 and 1, per literature source.*

---

### LABEL STUDIO JSON OBJECT

- *id* - A unique integer identifier assigned to each task in Label Studio.
- *data* - An object containing the text presented to the annotator.
- *annotations* - An array of annotation objects, containing one annotator's labelling of the given text. Each annotation object includes:
  - *id* - A unique identifier for the annotation.
  - *completed_by* - An integer ID of the annotator.
  - *created_at / updated_at* - Timestamps recording when the annotation was created and modified.
  - *lead_time* - The time (in seconds) the annotator spent on the task before submitting.
  - *was_cancelled* - A boolean flag indicating whether the annotator skipped the task without submitting any labels.
  - *ground_truth* - A boolean flag indicating whether this annotation has been designated as a ground-truth or gold-standard label.
  - *result* - An array of label objects. Each object contains:
    - *type* - The annotation control type (**'labels'**).
    - *from_name* - The name of the Label Studio interface control element that produced this result.
    - *to_name* - The name of the data object (**'text'**) to which the label is applied.
    - *value* - An object containing the specific label and positional metadata (character offsets for text spans).
    - *origin* - Indicates how the result was created; **'manual'** denotes a human-annotated label.
- *predictions* - An array of model prediction objects associated with the task, structured analogously to annotations. - Not relevant to CeLLaTe work
- *created_at / updated_at* - Timestamps for the task (distinct from individual annotations).
- *project* - The integer identifier of the Label Studio project in which the task sits.
- *meta* - An optional object for storing arbitrary task-level metadata that does not form part of the labelling interface.

---

**Figure S2.** *Outline of the Label Studio json file structure. The following description is tailored to the CeLLate dataset.*
